# Decoding the regulatory role of *relZ* in mycobacterial stress adaptation

**DOI:** 10.64898/2026.11.30.770126

**Authors:** Shubham Kumar Sinha, Raghav Worah, Kirtimaan Syal

**Author notes:** To whom correspondence should be addressed: Prof. Kirtimaan Syal, Genetics and Molecular Microbiology Laboratory, Department of Biological Sciences, Birla Institute of Technology and Science, Pilani, Hyderabad Campus, Jawahar Nagar, Kapra Mandal, Medchal District, Telangana 500078, India.

## Abstract

The second messenger (pp)pGpp mediated stringent response enables survival in hostile conditions, including exposure to antibiotics in mycobacteria. Surprisingly, (pp)pGpp are still detected upon knocking out (p)ppGpp synthetase-Rel. Such residual production has been attributed to RelZ, which has RNaseHII domain and can also make pGpp, in addition to (p)ppGpp. Previously, we have demonstrated that, like *rel*, *relZ* is expressed across all the growth phases, with its expression levels increasing significantly in the stationary phase. However, the specific role of RelZ remains unclear, especially given the presence of Rel as the primary (p)ppGpp synthetase. In this study, we characterized the phenotype of a *relZ* mutant in *Mycobacterium smegmatis*. Unlike Δ*rel*, Δ*relZ* did not display a change in cell length in the stationary phase in comparison to the wild-type (WT). Interestingly, upon exposure to antibiotics, WT cells underwent elongation, resulting in a reduced surface-to-volume (S/V) ratio, whereas *ΔrelZ* cells failed to exhibit this adaptive response. Δ*relZ* showed compromised tolerance to selected antibiotics. Additionally, *ΔrelZ* showed a pronounced defect in persister cell formation. Scanning electron microscopy revealed that biofilms formed by the Δ*relZ* showed more voids. Subsequently, atomic force microscopy demonstrated reduced biofilm thickness and surface roughness in the mutant. We checked the expression of selected genes that correlated with the observed phenotypes. Considering the defects in biofilm formation and antibiotic tolerance, lipidomic profiling was performed, revealing significant dysregulation of lipid composition in the *ΔrelZ* mutant, as determined by mass spectrometry. Together, our study revealed the key role of RelZ in stress adaptive response and survival of *M.smegmatis*.

**Importance:** Mycobacteria survive stress, including the presence of antibiotics, by (p)ppGpp-mediated stringent response. While Rel is considered the principal (p)ppGpp synthetase, the physiological contribution of small alarmone synthetase-RelZ has remained unclear. RelZ is a bifunctional small alarmone synthetase capable of synthesizing pGpp and (p)ppGpp and possessing RNase HII activity. Deletion of *relZ* compromised tolerance to multiple antibiotics, reduced persister cell formation, disrupted biofilm formation, perturbed lipid homeostasis, and abolished antibiotic-induced cell elongation, thereby lowering the surface-to-volume ratio. This study revealed an additional layer of stringent response regulation beyond Rel. Our findings highlight RelZ as an important determinant of mycobacterial survival, making it a potential therapeutic target for limiting bacterial persistence.

## INTRODUCTION

Bacteria constantly encounter diverse hostile environments in nature. They survive stress by giving a stringent response, a highly conserved regulatory mechanism mediated by the second messengers -guanosine 3’,5’-bis(diphosphate) (ppGpp) and guanosine 3’-diphosphate 5’-triphosphate (pppGpp) (collectively known as (p)ppGpp) (1). (p)ppGpp was first identified as the “magic spots” on thin-layer chromatograms of nucleotide extract derived from amino acid-starved *Escherichia coli* by Cashel and Gallant (2). These alarmones act as global regulators that reprogram cellular metabolism to promote survival (3, 4). Two decades ago, (p)ppGpp was discovered in *Mycobacterium tuberculosis* (Mtb) for the first time (5) and later in the same year, their findings were confirmed in *Mycobacterium smegmatis* (6). The Rel (bifunctional (p)ppGpp synthetase and hydrolase) has been shown to act as the principal mediator of the stringent response in all mycobacterial species (4, 7-9). In mycobacteria, (p)ppGpp enables physiological adjustments to stress by targeting enzymes involved in protein synthesis, DNA replication, and nucleotide synthesis, including GTP biosynthesis (3, 10). Apart from mediating bacterial stress responses, the alarmone molecules-(p)ppGpp regulate several other physiological processes, including growth, motility, biofilm formation, and long-term survival (1, 11, 12). Conventionally, this molecule was synthesized/hydrolyzed by RelA and SpoT in Gram-negative bacteria and the bifunctional Rel enzyme in Gram-positive bacteria, including mycobacteria (7). In addition to this classical *relA/spoT* homolog (RSH), the recent discovery of Short Alarmone Synthetases (SAS) and Short Alarmone Hydrolases (SAH) has altered the traditional understanding of the stringent response pathway (13, 14). Though, SAS have been implicated in antibiotic tolerance and survival in different bacterial species, their independent role, if any, remains unclear (10, 15, 16). Whether SAS potentiates the effects of RSH or it makes a new dimension of stringent response is not known.

Interestingly, the Δ*rel* from *M. smegmatis* still produced (p)ppGpp, which led to the discovery of another bifunctional (p)ppGpp synthetase-RelZ. Unlike Rel, it can also synthesize pGpp and exhibit RNase HII activity. RelZ hydrolyzes R-loops, assisting bacterial survival during replication stress by destabilizing stalled RNA polymerase helping in bacterial survival (17). RelZ is the only known synthetase enzyme with higher affinity for GMP than GDP or GTP, but it is still capable of ppGpp synthesis (18). pGpp was first discovered in *Bacillus subtilis* and actinobacteria (19). pGpp has been identified as one of the alarmone molecules with unique functions distinct from those of (p)ppGpp (20, 21). In *Enterococcus faecalis*, pGpp has been shown to downregulate guanosine 5’-triphosphate (GTP) biosynthesis (10). In *Bacillus* species, both pGpp and (p)ppGpp have been shown to interact with proteins involved in purine biosynthesis whereas GTPases is capable of controlling ribosome assembly or its activity have been actively regulated by (p)ppGpp alone suggesting differential functions of (p)ppGpp and pGpp (20). However, the role of pGpp in mycobacterial survival and stress response is still poorly understood.

Earlier, we have characterized the promoter of the *relZ* gene and observed it to be expressed more in the stationary phase suggesting a role in nutrient starvation. Interestingly, glucose supplementation alone in stationary phase has suppressed its expression (22). In this article, we have systematically studied the role of *relZ* in mycobacterial physiology and stress response. Does *relZ* have any role in persister formation? Does it help mycobacteria survive antibiotics? If yes, how? Does *relZ* play any role in maintaining shape and size of mycobacteria especially in the presence of antibiotics? Overall, the objective of our study was to decipher the role of *relZ* in mycobacterial adaptation and survival.

## MATERIAL AND METHODS

### Bacterial strains and growth conditions

*Mycobacterium smegmatis* wild-type (mc^2^155) strain, Δ*relZ* strain, and Δ*relZ*+pRelZ strain, Δ*rel*Δ*relZ,* Δ*rel*Δ*relZ*+pRelZ, Δ*rel*Δ*relZ*+pRel strain were cultured in Middle Brook 7H9 (MB7H9) broth with 2% glucose and 0.05% Tween 80. Kanamycin was used at a concentration of 25 μg/mL wherever required. For complementation, the *relZ* gene was cloned into the pMV261 vector with the constitutive HSP60 promoter to make Δ*relZ*+pRelZ and Δ*rel*Δ*relZ*+pRelZ. *rel* gene was cloned into pMV261 to make Δ*rel*Δ*relZ*+pRel. The list of strains used in this study, along with their sources, are presented in **Table 1**.

**Table 1.** Strains used in this study and their corresponding sources.

| **Strains** | **Description** | **Sources** |
|---|---|---|
| *M. smegmatis* mc<sup>2</sup>155 | Wild-type strain | (6) |
| Δ*relZ*<sub>Msm</sub> | *M. smegmatis* strain in which the *relZ* gene has been replaced with an Apramycin cassette | (17) |
| Δ*relZ*+pRelZ *(relZ*comp) | Δ*relZ*<sub>Msm</sub> strain of *M. smegmatis* complemented with the *relZ* gene; Kan<sup>R</sup> | Laboratory Strain |
| Δ*rel*Δ*relZ* (Double Knockout) | *relZ* deletion in a *relA/spot* deletion background (*relZ* and *rel* gene were replaced with apramycin and hygromycin) | (18) |
| Δ*rel*Δ*relZ* +pRelZ (DKO pRelZ) | Double Knockout strain of *M. smegmatis* complemented with the *relZ* gene; Kan<sup>R</sup> | Laboratory Strain |
| Δ*rel*Δ*relZ* +pRel (DKO pRel) | Double Knockout strain of *M. smegmatis* complemented with the *rel* gene; Kan<sup>R</sup> | Laboratory Strain |

### Antibiotic susceptibility assay

The antibiotic susceptibility assay procedure was adapted from elsewhere (23). Wild-type mc^2^155, Δ*relZ*, and Δ*relZ*+pRelZ were grown on MB7H9 media containing 0.05% Tween 80 and 2% glucose for 48 hours at 37 °C. The culture was subsequently diluted to 0.05 OD_600_ (optical density) for secondary inoculum under the same conditions. 100 µL of culture were added to each well of a 96-well plate containing three different concentrations of the test antibiotics. Wild-type mc^2^155, Δ*relZ, and* Δ*relZ*+pRelZ strains, without antibiotics, were used as the control. Meanwhile, MB7H9 broth, without culture and antibiotics, served as the blank. The experiment was conducted in biological triplicate. OD_600_ value was recorded every 6 hours. OD_600_ values were recorded until the culture reached the stationary phase using a BioTEK Epoch 2 Reader (Agilent Technologies). We tested multiple concentrations and selected one sub-MIC concentration for functional studies based on OD_600_ (24). The concentration of antibiotics used for the assay is listed in **Table S1.**

### REMA

MIC values were determined using the resazurin microtiter assay (REMA), as mentioned elsewhere (23). Briefly, the bacterial suspension was standardized to a 1.0 McFarland turbidity standard and then diluted 10-fold. 100 µL of the diluted culture were inoculated into 96-well microtiter plates containing a 2-fold dilution series of different antibiotics. The microtiter plates were sealed with parafilm and incubated at 37°C for 36 h in a humidified environment. Subsequently, 30 µL of 0.01% resazurin solution was added to each well, followed by a further 4 h of incubation. Bacterial growth was indicated by a colour shift in the resazurin dye from blue to pink. The MIC was defined as the lowest antibiotic concentration at which no colour change was observed. Concentrations of the various antibiotics used for the antibiotic MIC are listed in **Table S3**.

### Scanning electron microscopy analysis for planktonic bacteria

The protocol for sample preparation for SEM was adapted with some modifications from Jakkala, K., & Ajitkumar, P. (2019) (25). Mycobacterial cells (WT, Δ*relZ*, Δ*relZ*+pRelZ, Δ*rel*Δ*relZ*, Δ*rel*Δ*relZ*+pRelZ, Δ*rel*Δ*relZ*+pRel) were treated with antibiotics as required and compared with the negative control. Subsequently, cells were harvested and washed twice with 1X PBS. Cells were fixed with 2.5-5% glutaraldehyde by resuspending the pellet and incubated at 4°C for 60 min. The mycobacterial cells were centrifuged at 6000 rpm for 1-2 min. The supernatant was removed, and the pellet was washed thrice with 1X PBS. The pellet was resuspended in 1% Osmium tetroxide and incubated for 1 hour at room temperature. Mycobacterial cells were centrifuged and washed twice with 1x PBS, followed by dehydration through a graded ethanol series (35%, 50%, 75%, 95%, 99%). The dehydrated and dried sample was placed on a silicon wafer, which was then mounted on an aluminium stub using double-sided carbon tape. This was followed by gold sputter coating and imaging in the FESEM (FEI MAKE).

### Persister assay

The persister assay was adapted from Harms et al. 2017 (26) with modifications. A single colony of wild-type, Δ*relZ*, Δ*relZ*+pRelZ, Δ*rel*Δ*relZ,* Δ*relΔrelZ*+pRelZ, and Δ*rel*Δ*relZ*+pRel strain were inoculated from an MB agar plate into 5 mL of MB broth and cultured for 48 hours at 37 °C and 180 rpm. It was then diluted to 0.05 OD_600_ in MB7H9 media and cultured till stationary phase. At this point, a lethal concentration of different antibiotics was added. After antibiotic treatment, every 24 hours, 1 mL of culture was pelleted, washed with 1 mL of 1X PBS, resuspended in 100 μL of 1X PBS, and further diluted in sterile PBS before spreading on LB agar. The LB agar plates were incubated at 37 °C for 3 days. CFU counts were recorded after 3 days. For the endpoint persister assay, the culture treated with an antibiotic was harvested at 48 hours, followed by serial dilution. Each dilution was spotted (5 µL) on an LB agar plate and incubated at 37 ℃ for 72 hours. The concentration of antibiotics used for the assay has been enlisted in **Table S2**.

### SEM analysis for biofilm

The protocol for SEM analysis of biofilm was adapted from Raab, N., & Bachelet, I. (2017) (27). Briefly, silicon wafers were sterilized by immersion in 70 % ethanol, air-dried in sterile condition and exposed to UV light for 30 min. Sterile wafers were placed in a 6-well plate, and biofilms were grown in Sauton’s media supplemented with 2.5-5 % glycerol for 7 days at 37°C. Following biofilm formation, the media was aspirated, and the biofilm was fixed with 2% glutaraldehyde and incubated for 60 min at 4 °C. After glutaraldehyde fixation, biofilm was washed with 1x PBS thrice. The fixed biofilm was dehydrated through graded series of ethanol (35%, 50%, 75%, 95%, 99%). The biofilm was allowed to dry on a silicon wafer and subsequently, it was directly placed on SEM stubs, followed by gold sputter coating and imaging in the FESEM (FEI MAKE).

### Topography analysis of biofilm

The protocol for AFM sample preparation was adapted with some modifications from Jonas et. al (28). Biofilm was grown in Sauton’s medium supplemented with 2% glycerol (29). Briefly, the primary culture was diluted in Sauton’s media to an OD_600_ of 0.05. For biofilm formation, 5mL of diluted culture was added to each well of a six-well plate. The culture was incubated at 37°C in a moist chamber for 7 days without shaking. The formed biofilm was spread onto a silicon wafer, then dried for 3 to 4 hours. Atomic force microscopy (Nanosurf CoreAFM system) operated in tapping mode was used to characterize the biofilm architecture. Topography and phase images were acquired over 20 × 20 μm scan areas using a silicon nitride cantilever with a spring constant of 48 N/m and a resonance frequency of 190 kHz. Data were analyzed and processed using Gwyddion software. The 3D model and surface roughness have been reported as the root-mean-square height (Sq) in nanometres (nm).

### RT-qPCR

The protocol for RT-qPCR was adapted with some modifications from Kuldeep et.al (30). Wild-type, Δ*relZ*, Δ*relZ*+pRelZ,strains were cultured in 10 mL of MB7H9 medium containing 2% glucose and 0.05% Tween 80 for 48 hours. Cells were harvested by centrifugation at 6000 rpm for 5 min. RNA was isolated using the NucleoSpin RNA Kit (Macherey-Nagel, Germany) according to the manufacturer’s protocol, with minor modifications. Briefly, the bacterial cell pellet was resuspended in 350 µL of RA-1 buffer and vortexed vigorously to ensure complete mixing. A zinc bead was added to the suspension, and the mixture was incubated on ice for 5 min. Cell disruption was performed by bead beating at 5000 rpm for ten cycles of 30 seconds each, with a 1 min cooling period on ice between cycles to prevent overheating. The lysate was then centrifuged at 11,000 × g for 5 min at 4 °C, and the clear supernatant was carefully collected. The subsequent steps for RNA purification were carried out according to the manufacturer’s instructions. RNA concentration and purity were determined by measuring the A260/280 ratio, which was around 2.0. The cDNA synthesis was performed using the TaKaRa PrimeScript cDNA Synthesis Kit according to the manufacturer’s protocol. The cDNA generated with random primers was used for RT-qPCR with SYBR green (TaKaRa TB Green premix) as the indicator dye. RNA levels were normalized with respect to the *rpoB* gene. Experiments were performed in three biological replicates with each replicate assayed in technical triplicate.

### Lipid extraction

The extraction of whole-cell lipids was adapted with some modifications from Raghunandan et al. 2019 (31). Briefly, cells were normalised, harvested at the stationary phase at 5000 rpm, and rapidly frozen in liquid nitrogen. Cell pellets were thawed on ice, washed twice with ice-cold PBS, and then treated with chloroform:methanol (2:1, v/v), followed by vortexing and sonication (5 cycles, 30 s pulse, 59 s off, 40% amplitude) under cold conditions. Extracts were incubated overnight at 4°C with gentle rotation and then centrifuged (7000 rpm, 15 min, 4°C). The pellet was re-extracted twice with chloroform:methanol (1:1 and 1:2, v/v), and the mixture was incubated on a rotating shaker for 3 hours at room temperature. All supernatants were combined. The pooled extract was mixed with one-fourth volume of water for phase separation. The upper aqueous layer was removed, and the organic phase was dried under vacuum. Dried lipid residues were redissolved in methanol: acetonitrile: chloroform (1:1:0.1, v/v/v) for LC–MS analysis.

### LC-MS analysis

Analysis was performed using Agilent 6550 (Santa Clara, California, USA) coupled to a Quadrupole-Time of flight (Q-TOF) mass spectrometer G6550A. Both systems were operated and controlled by Agilent’s MassHunter software. The lipidomic separation was achieved by reverse-phase liquid chromatography on a C18 reversed-phase column. 5μl of the sample was injected into the column with a preset column temperature of 30°C. For each sample, the run time was 70 min with a flow rate of 0.800mL/min. The mobile phase consisted of water (0.1% formic acid) for channel A, and acetonitrile for channel B, as solvents, following a gradient-based elution method. The mass spectrometer was operated in positive resolution mode with electrospray ionization source over a mass range of 100 to 3000 Da. The spectrum was acquired at a scan rate of 1.00 spectra/ sec. The gas temperature was kept at 27°C, with the gas flow at 11 L/ min. The capillary voltage was maintained at 2.0 kV. Data acquisition was carried out in profile mode and data pre-processing was done using MS converter (Proteowizard 3.0). These files were then uploaded into MSDIAL 4.9, where data transformation was performed using the centroid feature. The data set was generated and matched with database for nomenclature using LipidMaps. The annotated set of data was subsequently uploaded to Metaboanalyst 6.0, for statistical one-factor analysis. The analysis was performed after median, log transformation, pareto-based scaling for normalization. Volcano plots were generated using the MetaboAnalyst. Plots display log₂ fold change (x-axis; direction: Δ*relZ*/WT; FC threshold: 2.0) versus -log₁₀ FDR-adjusted p-values (y-axis; FDR threshold: 0.05), with equal group variance assumed. The lipid species below p>0.05 were not significant.

### Zeta potential

The protocol for sample preparation for determining zeta potential was adapted from Jakkala, K., & Ajitkumar, P. (2019) (25). All three strains were cultured at 37°C for 2 days in MB7H9 medium and then diluted to an OD_600_ of 0.05 in the same medium. Following an overnight incubation to reach an OD_600_ of ≈1.2, the cells were centrifuged at 5,000 rpm for 10 min, washed three times with 10 mM PBS (pH 7.2), and resuspended in the same buffer at an OD600 of 0.15. Gentle mixing was carried out to avoid the clump formation. PBS (700 µl) was loaded into disposable folded capillary cells (Omega cuvette) and equilibrated at 25 °C for 2 min in the instrument, followed by sample loading (Litesizer DLS 700). Measurements were recorded using automatic voltage selection, with 100 runs per measurement to ensure high statistical confidence and minimize electrode polarization effects. Assays were performed in triplicate and repeated at least twice to ensure reproducibility.

### EtBr efflux pump assay

The efflux assay was adapted from Li et al. with modifications. (32). All three strains were cultured at 37°C for 2 days in MB7H9 medium and then diluted to an OD_600_ of 0.05 in the same medium. Following an overnight incubation, OD_600_ of ≈1.2 was achieved, the cells were centrifuged at 5,000 rpm for 10 min, washed twice with 1X PBS (pH 7.2), and resuspended in the same buffer at OD_600_ of 0.4. Cells were aliquoted into 96-well plates and incubated with 2 μg/mL EtBr, with or without the efflux inhibitor verapamil at 150 μg/mL. The plates were incubated for 45 min, and fluorescence readings were recorded at 3-min intervals (excitation 544 nm, emission 590 nm) using a Spectramax i5. Fluorescence was normalized to time-zero readings and bacterial density. The experiments were conducted in triplicate and repeated at least twice to ensure reproducibility.

### Statistical analysis

Statistical analyses were performed using GraphPad Prism version 8. Differences among multiple groups were assessed using a one-way ANOVA followed by Tukey’s multiple comparisons test. Data are presented as mean ± SD; p < 0.05 was considered statistically significant.

## RESULTS

### The Δ*relZ* strains are susceptible to a broad spectrum of antibiotics

Antibiotic tolerance in mycobacteria is linked to (p)ppGpp-mediated stringent response (33). Earlier, RelZ was reported to be crucial for survival in UV stress and survival under hostile conditions (18, 34), however it was unclear whether specific cascades, including translation, transcription, and DNA replication, become more vulnerable to inhibition in Δ*relZ* strain in comparison to the WT. The minimum inhibitory concentrations (MICs) of the tested antibiotics were determined using a resazurin-based assay, where no detectable differences in MIC values were observed among the strains for most of the antibiotics tested. We assessed growth dynamics with sub-MIC values for 25 different inhibitors, which could broadly target cell wall, protein synthesis, DNA synthesis, transcription, and metabolic pathways. It was found that Δ*relZ* were more susceptible to the selected inhibitors in comparison to the wild type. The growth profiles of the WT, Δ*relZ*, and complemented strains were compared during exposure to various antibiotics (Figure 1). The Δ*relZ* strain exhibited reduced growth in comparison to the WT strain across most of the tested conditions, including exposure to antibiotics targeting cell wall synthesis, nucleotide metabolism, and protein synthesis. Notably, the complementation reverted the growth defect in all tested conditions, with growth profiles closely resembling to the WT strain. The CFU of all three strains were assessed at the start of the experiment and observed to be nearly equal. The reduced stationary-phase cell density observed for the mutant following antibiotic exposure suggests that the *relZ* mutant’s ability to tolerate antibiotic stress is compromised. These observations suggest that deletion of *relZ* negatively affects mycobacterial growth during antibiotic exposure, whereas complementation restores the WT growth phenotype, with the extent of recovery varying depending on the antibiotic tested **(Figure 1)**. As Δ*relZ* was observed to be defective in tolerating a broad spectrum of antibiotics, we did EtBr efflux assay, the Δ*relZ* showed higher fluorescence than WT, further restored to WT levels in the Δ*relZ*+pRelZ **(Figure S1a)**. Even with the efflux inhibitor verapamil, Δ*relZ* accumulation remained elevated **(Figure S1b)**, suggesting permeability defects in addition to efflux pump failure.

**Fig 1.**
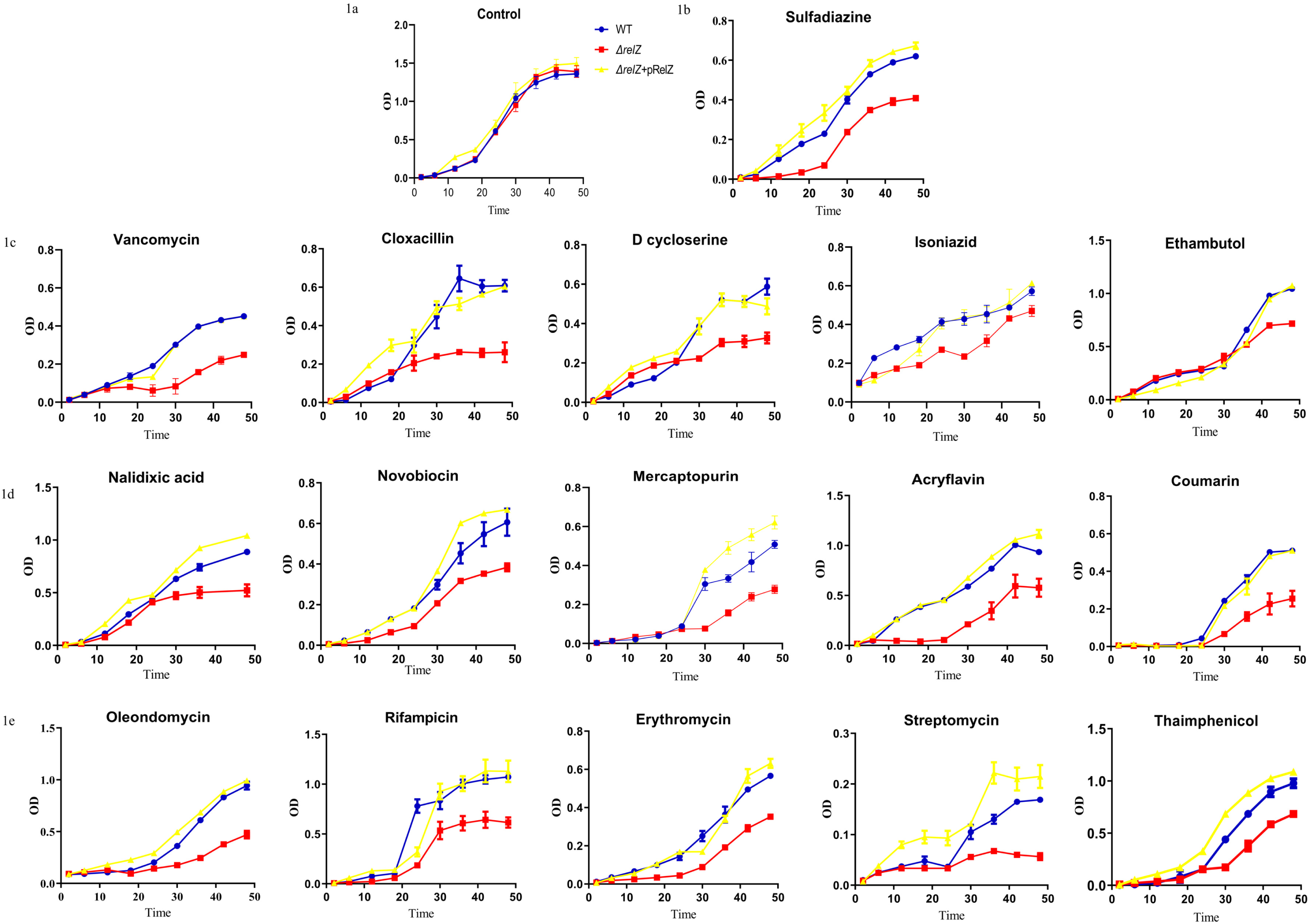
Growth curve of strains. **1a.** The growth curve of wild type, Δ*relZ*, Δ*relZ*+pRelZ without any antibiotics. **1b.** The growth of strains in the presence of a metabolite inhibitor, **1c** in the presence of cell wall inhibitors**, 1d** in the presence of DNA inhibitors, and **1e** in the presence transcription/translation inhibitors, respectively.

### *relZ* regulates cell shape and size under stress conditions

Bacteria adapt to stress through controlled cell elongation by reducing the surface-to-volume ratio, an evolutionarily conserved survival strategy (35, 36). Strains devoid of (p)ppGpp exhibit elongated cells in both *E. coli* and *M. smegmatis* (30, 37). As shown elsewhere, Δ*rel* was more tolerant to antibiotics, and the strain was also elongated, providing the morphological basis of its tolerance to antibiotics(30). As *relZ* can synthesize (pp)pGpp, We hypothesized that deletion of *relZ* might alter the physiological phenotype of the strain. Therefore, we performed SEM analysis on wild-type, Δ*relZ*, Δ*relZ*+pRelZ, Δ*rel*Δ*relZ*, Δ*rel*Δ*relZ*+pRelZ, and *ΔrelΔrelZ*+p*Re*l measuring 100 cells per strain from multiple micrographs. Unexpectedly, no significant differences in cell length were observed under normal conditions, with a median length of approximately 2.1 μm across the strains, except Δ*rel*Δ*relZ*+pRelZ, which is slightly elongated consistent with the expected phenotype like Δ*rel* **(Figure 2a).** Then, with an aim to check if *relZ* plays any role in controlling cell length under stress condition such as presence of antibiotics, we treated all six strains with a different spectrum of antibiotics and then performed SEM analysis. Cells were treated with first line of antibiotics used in antituberculosis treatment in addition to commonly used antibiotics including ethambutol, isoniazid, streptomycin, tetracycline, rifampicin, pyrazinamide, and sulfadiazine. We found that in all antibiotic treatments, the Δ*relZ* strain remained the same as in the control, that is, 2μm, whereas wild-type and Δ*relZ*+pRelZ cells were elongated, ranging from 3μm to 4μm **(Figure 2b, 2c).** We have plotted graph comparing cell length distributions between the untreated condition and antibiotic-treated condition in different bacterial strains **(Figure 2C).** Δ*rel*Δ*relZ and ΔrelΔrelZ+*pRel failed to exhibit cell elongation under stress conditions, as they lack the *relZ* gene, supporting its role in stress-induced cell elongation. Expectedly, *ΔrelΔrelZ*+pRelZ reverted the elongation defect and was observed to be elongated when compared to *ΔrelΔrelZ*. Such elongation reduced effective antibiotic penetration and created physiological heterogeneity within the population, which could improve survival during treatment (38). Evidently, the restoration of elongation in the Δ*relZ*+pRelZ strain confirmed such function. These results explained the Δ*relZ* strain to be sensitive to antibiotics as it is unable to activate its cellular elongating mechanism. Taken together, *relZ* was observed to play a unique role in stress-induced morphological adaptation, thereby enhancing bacterial survival during antibiotic challenge.

**Fig 2.**
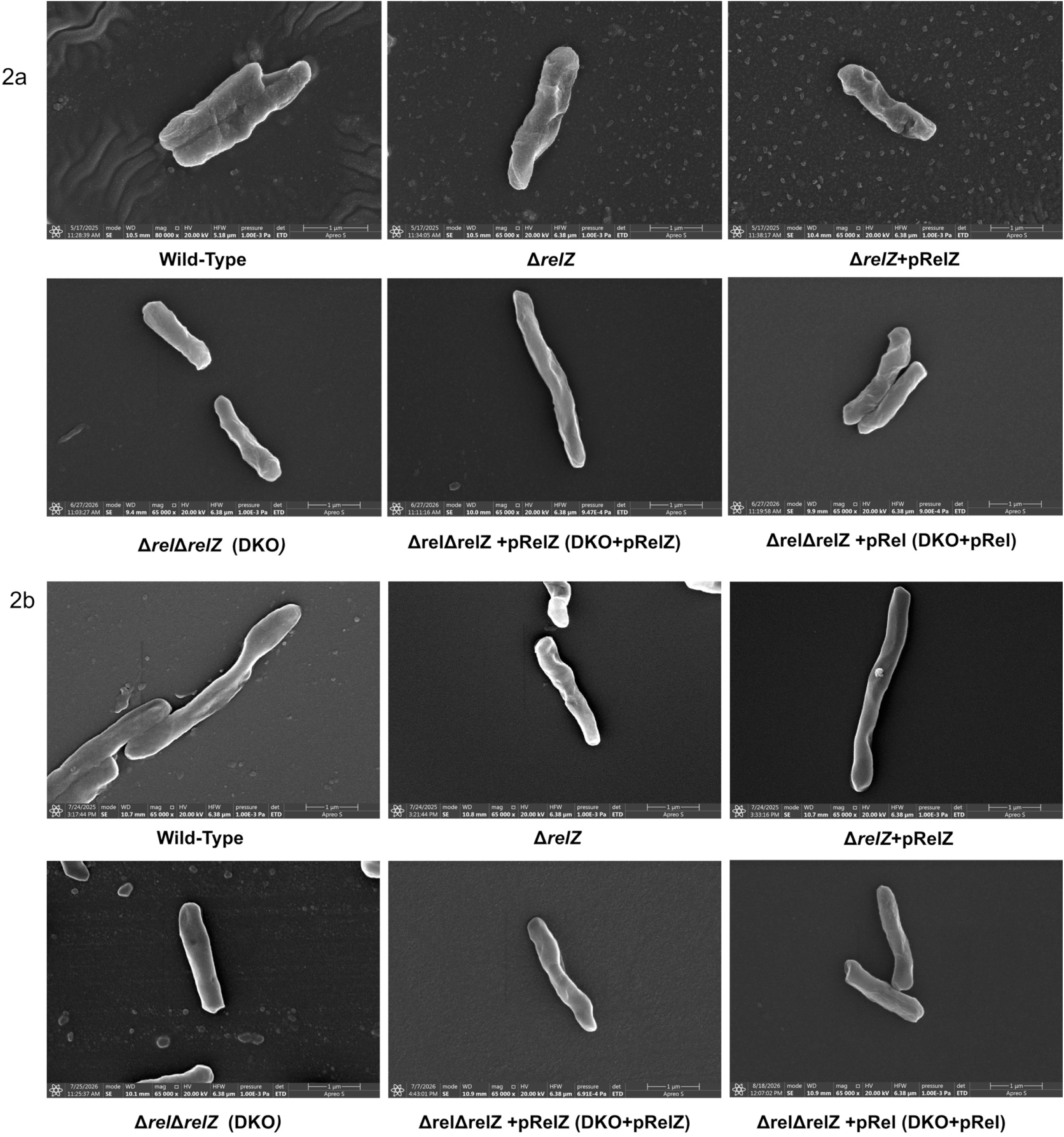
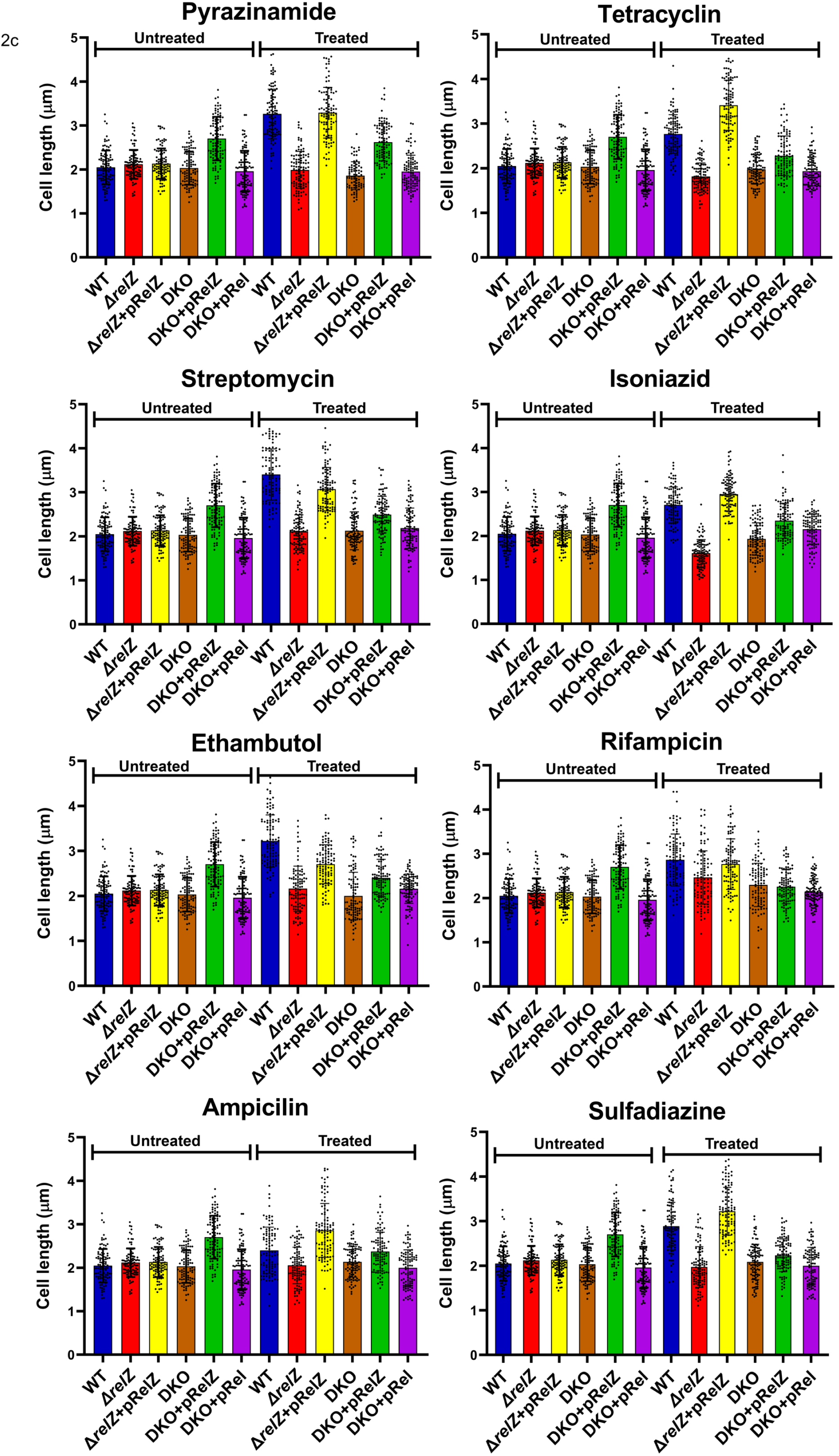
Scanning electron microscopy of wild type, Δ*relZ*, Δ*relZ*+pRelZ, Δ*rel*Δ*relZ,* Δ*rel*Δ*relZ*+pRelZ, and Δ*rel*Δ*relZ*+pRel. **2a**. SEM image for wild-type, Δ*relZ*, Δ*relZ*+pRelZ, Δ*rel*Δ*relZ,* Δ*rel*Δ*relZ*+pRelZ, and Δ*rel*Δ*relZ*+pRel under untreated condition **2b**. Representative SEM image of strain under antibiotic stress (pyrazinamide)(scale bar-1 µm). **2c**. Cell length distribution analysis under untreated condition and antibiotic-treated condition. Lengths of 100 cells of each strain from different electron micrographs were measured and plotted.

### *relZ* mediated persistence

Persisters are transient, slow-growing, antibiotic-tolerant bacterial cells that enable survival in hostile conditions. At any given time, persister cells constituted a small proportion of the actively growing bacterial population. Second messenger (p)ppGpp has been shown to play a vital role in the formation of persister cells (26). Since, the knockout strain was sensitive to antibiotics and failed to adapt the elongation mechanism, this result prompted us to evaluate the persistence frequency of the Δ*relZ* strain along with other 5 strain against the first line of TB drugs. We followed the dynamics of persister prevalence in all strains for 120 h in the presence of 10X MIC of the antibiotics, and the profiles differed markedly between drugs. The first line of TB drugs, such as pyrazinamide, isoniazid, ethambutol, streptomycin and rifampicin, were used for assessing the persister cell population of Wild-type, Δ*relZ*, Δ*relZ*+pRelZ, Δ*rel*Δ*rel*Z, Δ*rel*Δ*relZ*+pRelZ, *ΔrelΔrelZ*+pRel. Persister prevalence was calculated to see how common persister cells are in the WT when compared to the mutant **(Figure 3)**. Persister prevalence was generally higher in the wild-type strain than in the other strains across the five antibiotics, with distinct drug-dependent responses. Isoniazid reduced prevalence in all strains, with the strongest declines in the Δ*rel*Δ*relZ* and Δ*rel*Δ*relZ*+pRel compared with the wild type. Streptomycin causes the persister frequency reduction mostly in Δ*relZ* and Δ*rel*Δ*relZ*+pRel. Ethambutol has more prevalence of the wild type and *ΔrelΔrelZ*+pRel, and very less prevalence of *ΔrelZ* and *ΔrelΔrelZ*+pRel. Similarly in rifampicin wild type prevalence was most and *ΔrelZ* was compromised in forming persister cell. In pyrazinamide, *ΔrelZ* was also less prevalent, and *ΔrelΔrelZ* was more compromised. Overall, the *ΔrelZ* and *ΔrelΔrelZ* strains generally showed lower persister frequency than the wild type; the *ΔrelΔrelZ*+pRel strain behaved almost like *ΔrelZ*, and its frequency was also compromised, and *ΔrelZ*+pRelZ partially restored the wild-type response. Collectively, these findings demonstrate that persister prevalence varies substantially with both antibiotic exposure and strain background, underscoring the drug-specific nature of persister dynamics. To further validate the results, an additional endpoint assay was performed at 48 hrs. We spotted 5μL of treated culture in LB agar and incubated it for 48 hours. We found a similar pattern as Δ*relZ* was compromised, and the Δ*relZ*+pRelZ rescued this defect **(Figure S2).**

**Fig 3.**
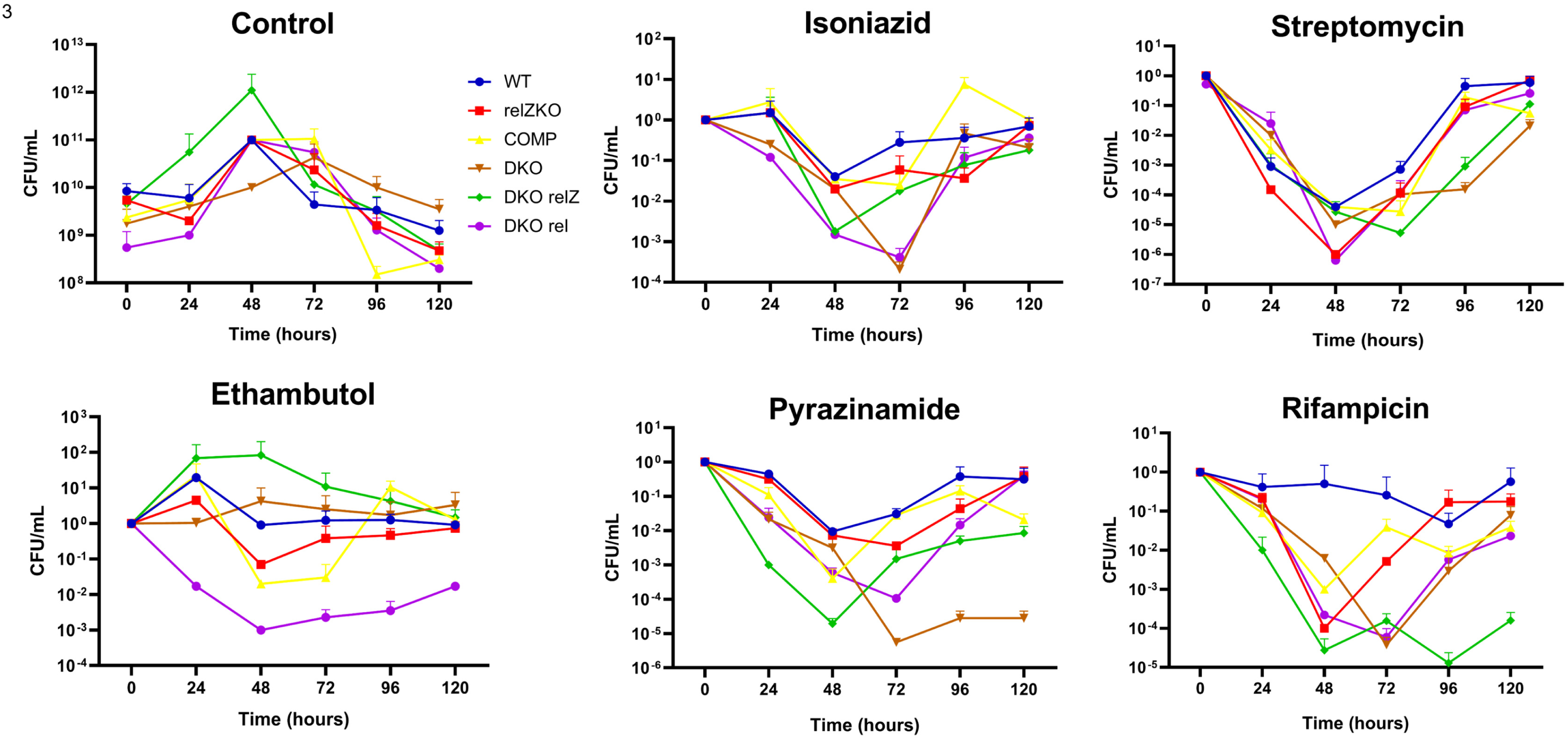
Persister Assay. Frequency of persister cells for each data point reported for wild type, Δ*relZ*, Δ*relZ*+pRelZ, Δ*rel*Δ*relZ,* Δ*rel*Δ*relZ*+pRelZ, and Δ*rel*Δ*relZ*+pRel. strain across the first line of TB drugs.

### Comparative analysis of biofilms

In nature, *M. smegmatis* could exist either as free-living planktonic cells or as structured biofilms. Specifically, biofilm formation is a feature of the stringent response phenotype. Previously, Petchiappan et al. demonstrated that biofilm formation is partially disrupted in Δ*relZ* (18). After observing the ultrastructure of planktonic cells under SEM and Δ*relZ* strain was unable to give stress response, we investigated how Δ*relZ* compromises the bacterial survival in their niche by examining their biofilm and characterize the defective attributes. We conducted SEM and AFM topographic analysis of biofilms **(Figure 4a)** to examine the underlying morphological organization, structure, and biophysical characteristics, such as roughness and thickness **(Figure 4b, 4c, 4d)**. Scanning electron microscopy (SEM) analysis of biofilms revealed differences in structural and morphological organization between WT, Δ*relZ*, Δ*relZ*+pRelZ, Δ*rel*Δ*rel*Z, Δ*rel*Δ*relZ*+pRelZ, and Δ*rel*Δ*relZ*+pRel at 10 µm scales. Wild-type biofilm displayed a dense, interwoven fibrillar structure, with numerous individual rod-shaped bacterial cells prominently embedded throughout the field with minimal voids. Δ*relZ* biofilms, in contrast, exhibited matrix disruption, characterized by empty spaces, fewer fibrillar clusters, and substantially fewer visible bacterial cells, with more voids. Δ*relZ*+pRelZ strain biofilms fully restored the WT phenotype, showing equivalent dense bacterial networks, abundant embedded cells, and low porosity matching WT. Δ*rel*Δ*rel*Z, Δ*rel*Δ*relZ*+pRelZ, Δ*relΔrelZ*+pRel biofilm was fully disrupted in which Δ*rel*Δ*rel*Z having very thin compromised structure with more empty spaces when compared to other strains. Δ*rel*Δ*relZ*+pRel displayed biofilm phenotype comparable to *ΔrelZ.* Δ*rel*Δ*relZ*+pRelZ biofilm was also disrupted, which shows the role of *rel* and *relZ* in biofilm formation. AFM topographic imaging revealed different architectural changes. WT biofilms exhibited a mean thickness of 4.9μm with considerable surface roughness (RMS roughness = 910 nm), reflecting a dense, wrinkled extracellular matrix. In contrast, the Δ*relZ* displayed significantly thinner biofilms, measuring 2.1μm, with reduced roughness (RMS = 690nm), suggesting impaired extracellular matrix deposition and structural integrity. The Δ*relZ*+pRelZ partially rescued these defects, achieving an intermediate mean thickness of 3.5μm and an elevated roughness (RMS = 1100 nm), which confirms that *relZ* contributes to biofilm topography **(Figure 4e)**. Taken together, although Δ*relZ* had the capacity to form a biofilm which was partially disrupted, its SEM and AFM analysis revealed compromised biofilm formation, where thickness was observed to be reduced by ∼57% (2.1 vs. 4.9 μm in WT) with RMS roughness 690 vs. 910 nm, potentially due to the defect in extracellular polymeric substance (EPS) deposition.

**Fig 4.**
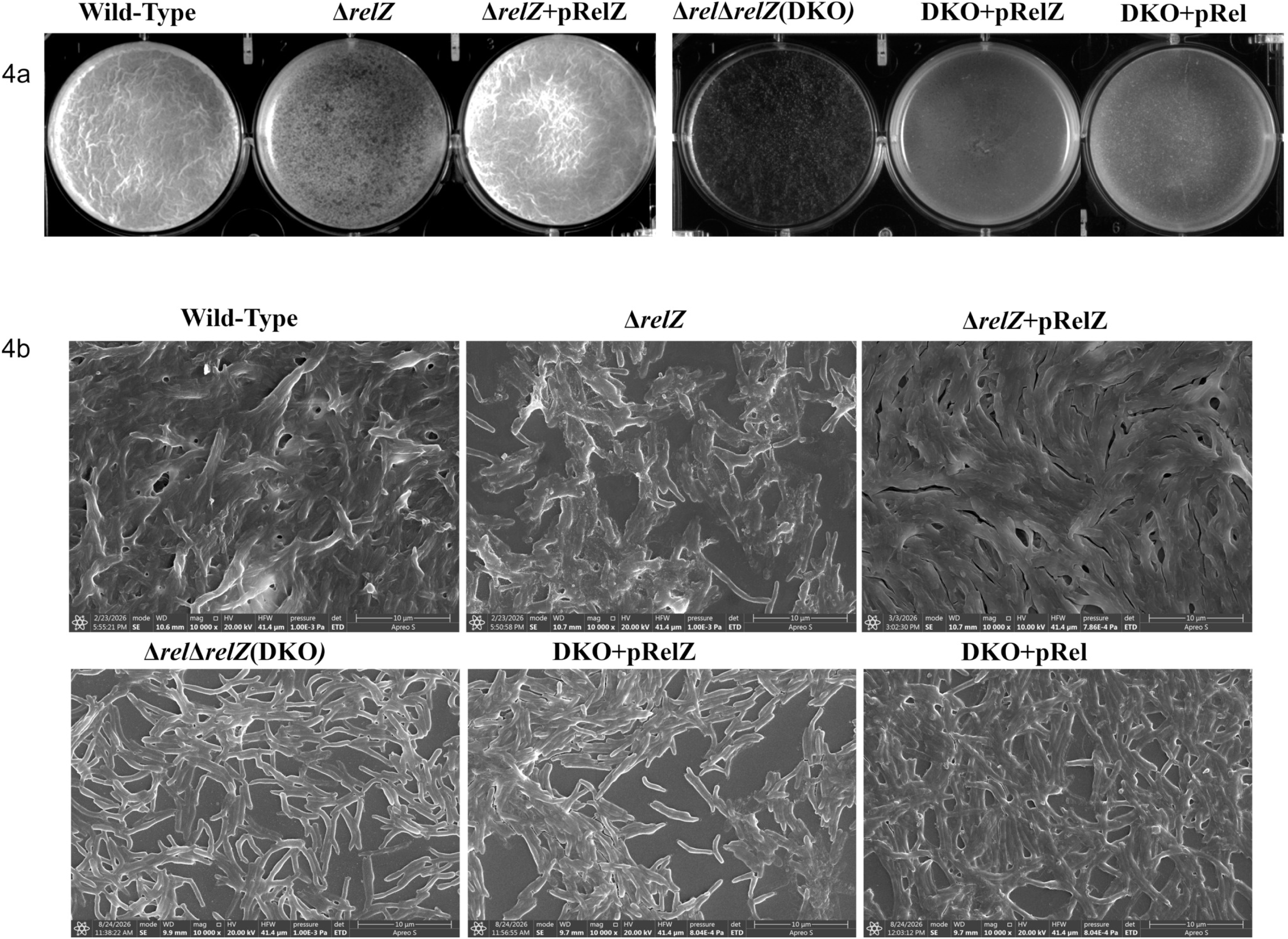
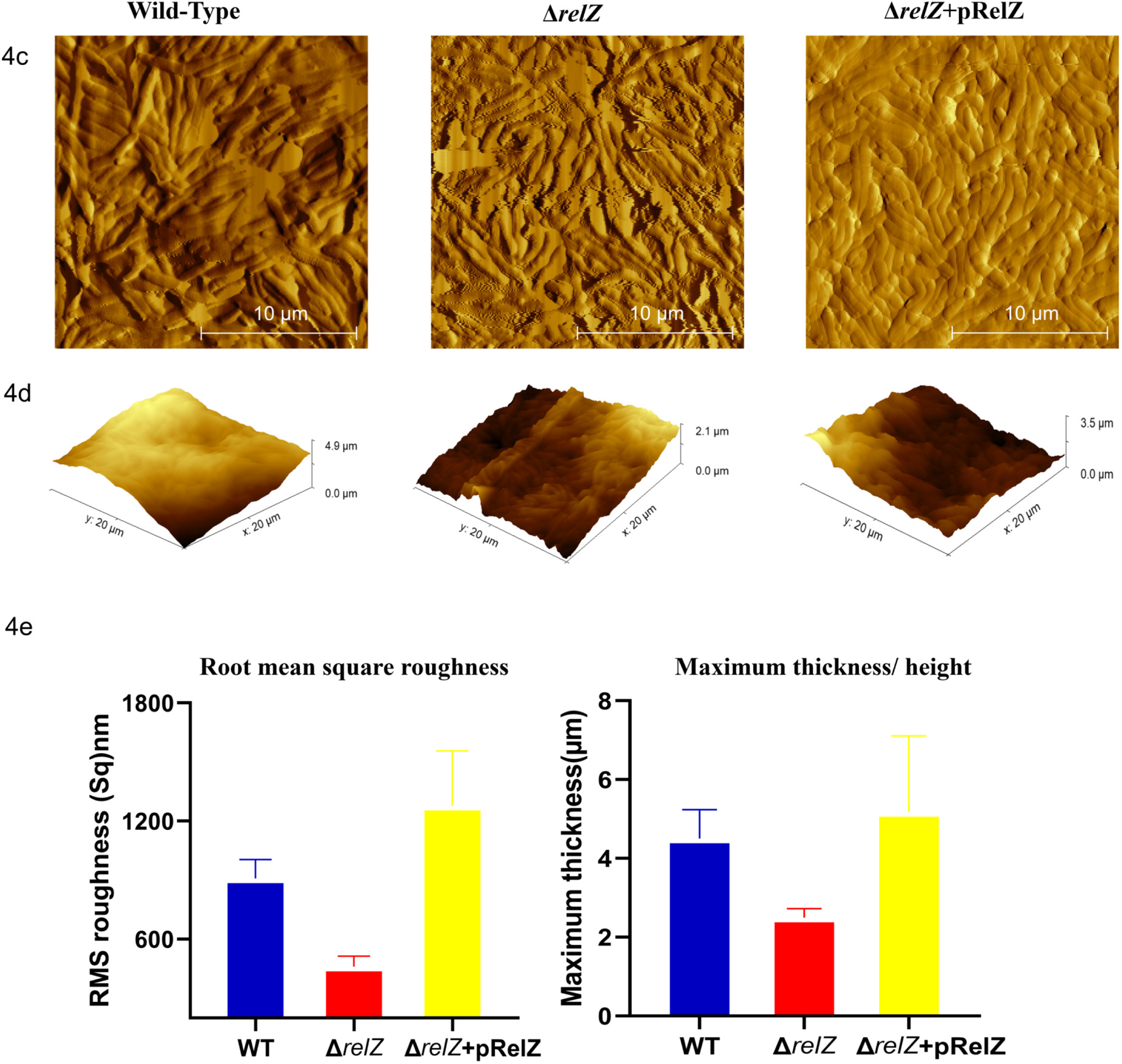
The topographical characterization of Biofilms by SEM and AFM. **4a.** Biofilm of WT, Δ*relZ*, Δ*relZ*+pRelZ, Δ*rel*Δ*relZ,* Δ*rel*Δ*relZ*+pRelZ, and Δ*rel*Δ*relZ*+pRel. **4b.** SEM image for biofilm at 10000 magnifications. **4c.** AFM image of the biofilm. **4d.** The 3D model of the biofilm. **4e**. The RMS roughness and thickness of biofilm were calculated from three biological triplicates.

### *relZ* regulates the expression of various genes

RT-qPCR was carried out on specific genes involved in membrane lipid biosynthesis, cellular processes, and metabolic pathways to elucidate the molecular basis of the phenotypic variation observed in the Δ*relZ*. Gupta et al. showed the gene expression through RT-qPCR of genes including propane monooxygenase coupling protein, TetR family transcriptional regulator, pyruvate dehydrogenase E1 alpha subunit, etc. in (p)ppGpp mutant stress response mechanisms (30). Building on their approach, we analyzed their gene panel alongside additional targets to characterize the defective nature of the Δ*relZ* strain. A total of 18 genes representing distinct functional categories including transcription factor (tetR1, tetR2-TetR-family regulators potentially linked to drug efflux and/or lipid catabolism pathways), phosphate transport (phosphate import ATP binding protein), energy metabolism (pyruvate dehydrogenase E1 component), fatty acid biosynthesis (*fabD*, fatty acid synthetase, fatty acid desaturase, *kasA*), antibiotic modification (rifampicin ADP ribosyl transferase), DNA gyrase (*gyrA*), glycolipid biosynthesis (gpl biosynthesis), oxidative stress response (*cydA*), outer membrane function (Porin), carbohydrate metabolism (glycosyl transferase), and monooxygenase function (propane monooxygenase coupling) were analysed (Figure 5a) Notably, many genes were observed to be downregulated in the Δ*relZ* strain. The *tetR* gene, linked to drug efflux and lipid metabolic pathways, was significantly downregulated in the Δ*relZ* strain. The pyruvate dehydrogenase E1 component was also downregulated, suggesting impairment of central carbon metabolism in the mutant. The *gyrA* gene, involved in supercoiling and topoisomerization, was also observed to express less than WT. The glycosyltransferase gene showed significant downregulation potentially compromising cell wall function. Notably, the *Arr* (rifampicin ADP-ribosyl transferase) gene was downregulated, indicating reduced expression of the antibiotic modification enzyme in the Δ*relZ* strain. The gpl biosyn gene, involved in glycolipid biosynthesis, was substantially reduced in the mutant.

**Fig 5a.**
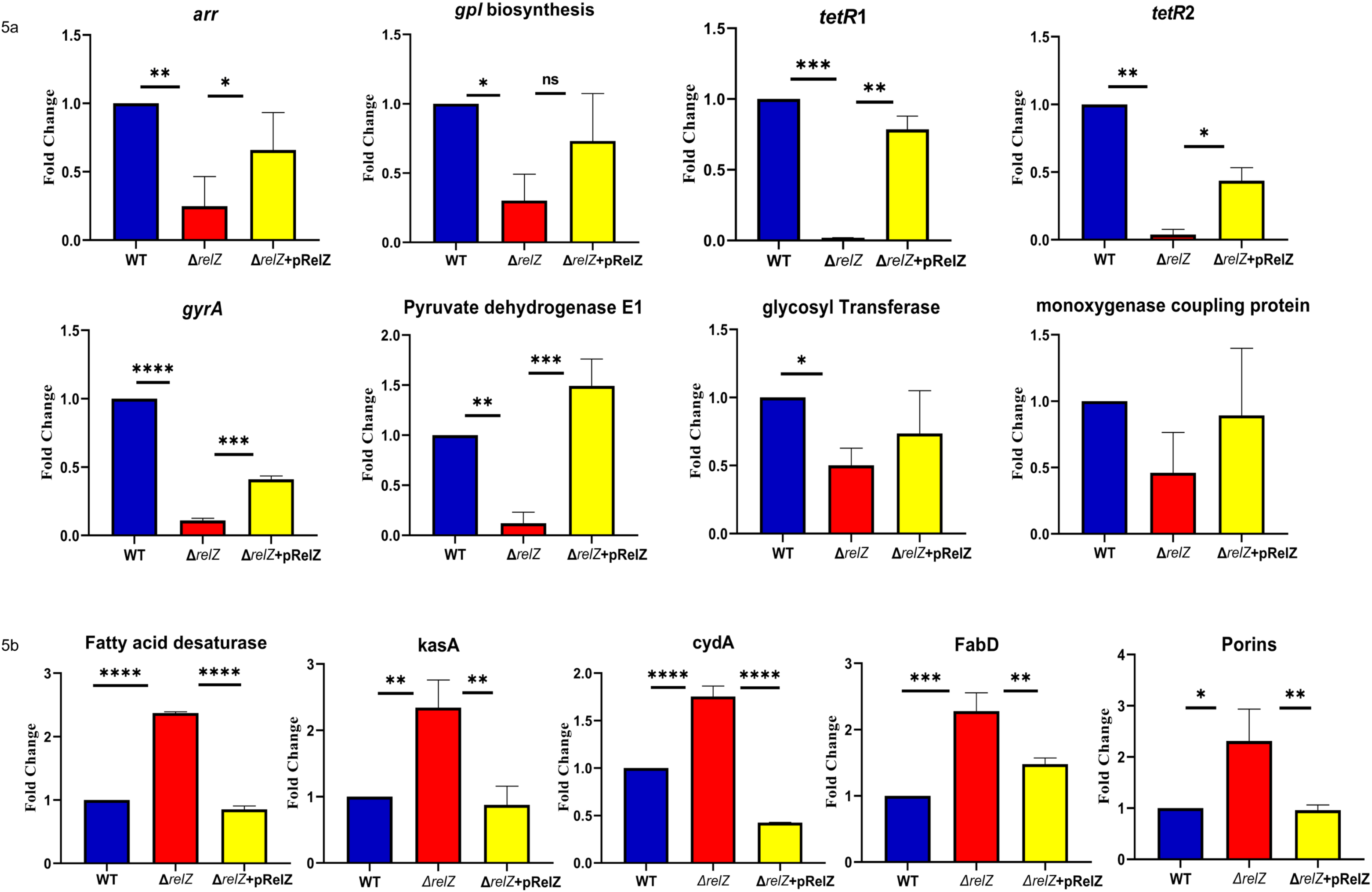
RT-qPCR of a gene related to metabolic pathways and cell wall metabolism. RT-qPCR analysis shows this gene is downregulated in the Δ*relZ.* **5b.** RT-qPCR of genes related to the cell wall, electron transport chain, and Porins. RT-qPCR analysis shows this gene is upregulated in the Δ*relZ* strains

Interestingly, RT-PCR analysis also revealed upregulation of several genes as well in the *ΔrelZ* strain in comparison to the wild type, suggesting compensatory responses to the genetic disruption. Fatty acid synthesis gene, including Fatty acid desaturase, *fabD*, and *kasA*, was upregulated. Upregulation of fatty acid desaturase in Δ*relZ* could potentially convert more saturated fatty acids into unsaturated fatty acids, increasing membrane fluidity and signalling demands for more substrate lipid, which might stimulate *kasA* and *fabD*, leading to their upregulation. The *cydA* gene, encoding cytochrome bd oxidase, was upregulated, suggesting enhanced oxidative respiration or stress-response activation. The porin gene, encoding outer membrane porins, showed 2.-fold upregulation, suggesting potential alterations in membrane permeability or protein import systems **(Figure 5b)**. Expectedly, the Δ*relZ*+pRelZ restored expression levels, directly attributing these changes to *relZ* gene. Genes used for RT-qPCR are listed in Table S4.

### Lipid profile of Δ*relZ* strain

Previously, biofilm defects and antibiotic susceptibility have been directly correlated with lipid composition (18, 23), so we performed lipidomic analysis of all three strains. Volcano plot of LC/MS data identified 738 features across three biological replicates of the Δ*relZ* mutant and wild-type *M. smegmatis*. Negative values in blue corresponded to downregulated lipid species, whereas positive values in red showed upregulated lipid species in the Δ*relZ* compared to the wild type strain. Thirty-three lipid species were observed to be downregulated, and 26 unique lipid species were observed to be upregulated **(Figure 6)**, indicating pronounced remodeling of membrane lipid in the mutant. Evidently, Δ*relZ*+pRelZ rescued the defect. Overall, lipidomic analysis showed higher levels of neutral storage lipids such as triacylglycerols (TAG), diacylglycerols (DG), and monoacylglycerols (MG) in wild-type in comparison to the Δ*relZ* strain. Under stress conditions, the accumulation of storage lipids has been reported in

**Fig 6.**
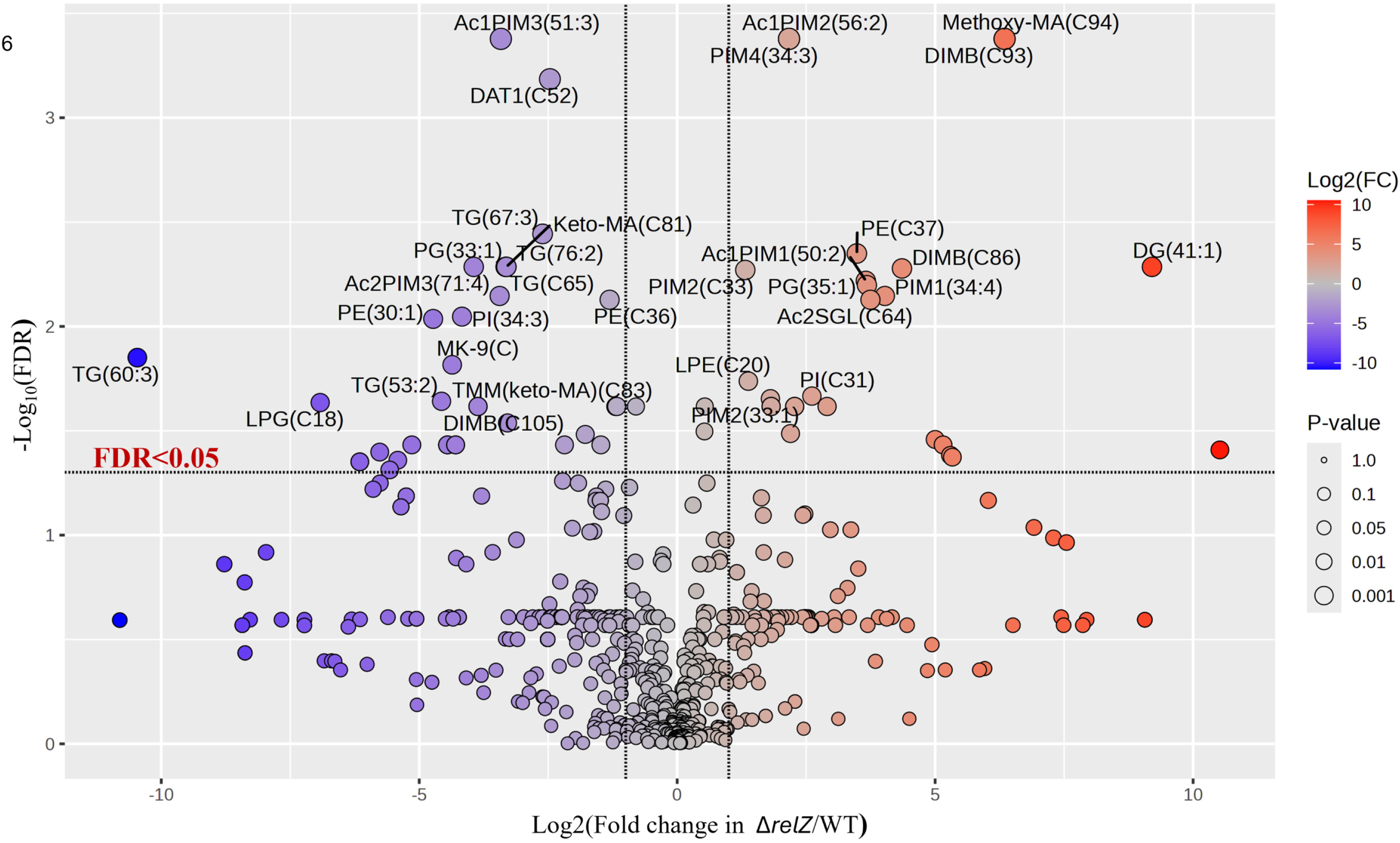
The volcano plot of the lipid profile of Δ*relZ* against WT. The volcano plot was generated using untargeted LC-MS data from biological triplicates, plotting log2 fold change on the x-axis versus negative log10(p-value) on the y-axis. Plot was in the direction of Δ*relZ/*/WT.

*M. smegmatis*, involving reallocation of carbon resources to buffer energy for dormancy and persistence (39). This downregulation in Δ*relZ* indicated a stringent response impairment, consistent with defective persistence observed in persister assays. Few of the structural lipids found in the plasma membrane, including phosphatidylglycerol (PG), phosphatidylinositol (PI) phosphatidylinositol mannosides (PIMs), Lyso-phosphatidylinositol mannosides (LPIM), lyso-phosphatidylinositol (LPI), and cardiolipin were downregulated in the Δ*relZ* strain. These lipids have been shown to be involved in maintaining membrane integrity, membrane potential, cell division, and osmotic tolerance (39-41). Their downregulation could potentially compromise these crucial functions which may further result in membrane damage and increased permeability in the Δ*relZ* strain. Interestingly, in contrast, selected cell wall structural lipids, such as α-mycolic acid, keto-mycolic acid, PDIM (Phthiocerol Dimycocerosates), and phthioceranic acid, were also upregulated. Although MA acids were more abundant in the Δ*relZ* strain, downregulation of transport intermediates such as TMM-methoxy MA (Trehalose Monomycolate) and TMM-keto MA could potentially arise from a lack of transport of mature mycolic acids to the cell membrane, which might also lead to wall thinning (42). Lipid profiles of all differentially regulated lipids were presented in **Figure 7** (as a heatmap).

**Fig 7.**
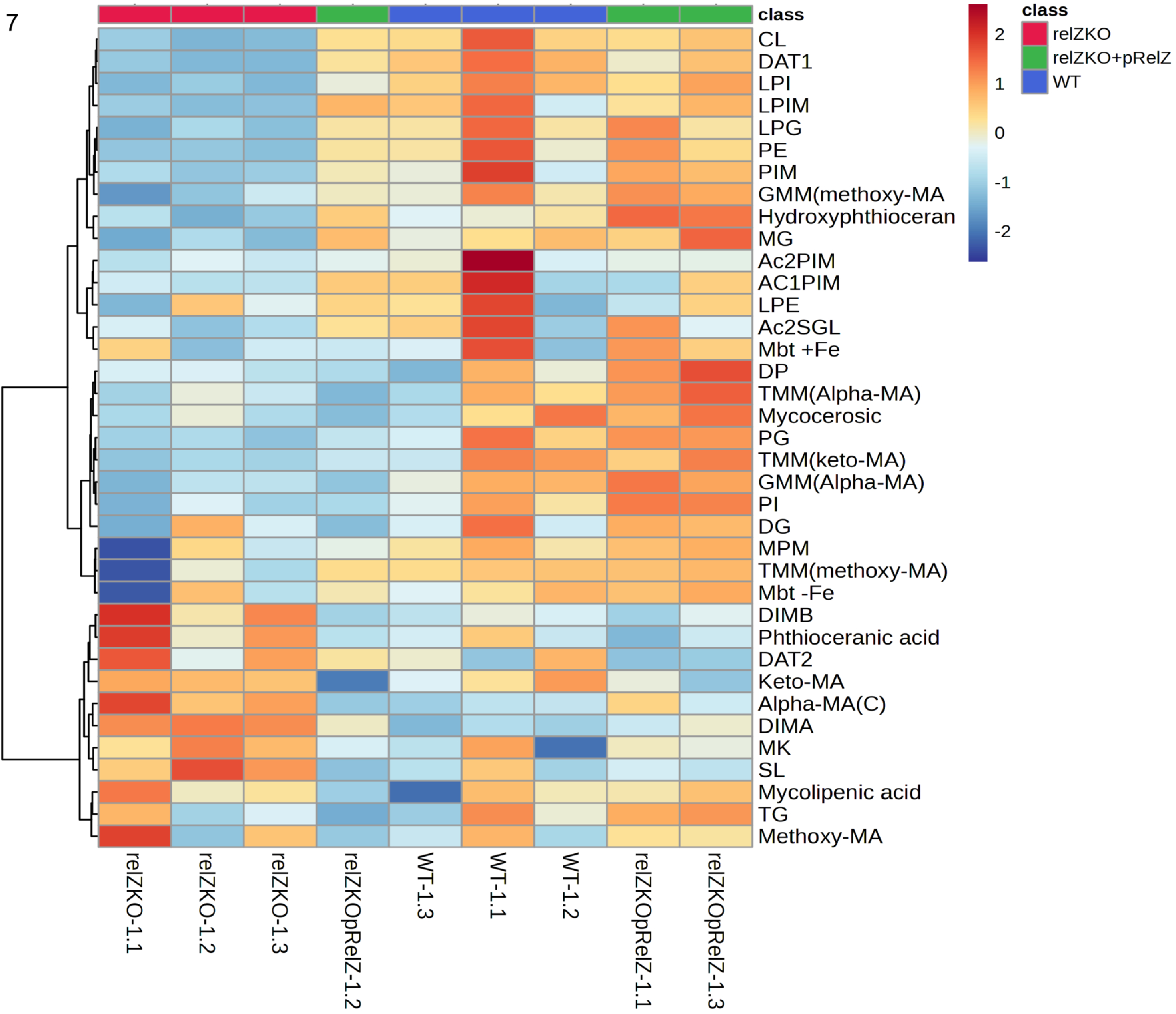
The heat map of the lipid profile of WT, Δ*relZ (relZ*KO), and Δ*relZ*+pRelZ(*relZ*KOpRelZ) strain. Many lipids were differentially regulated in *the* Δ*relZ* strain suggesting the role of the *relZ* gene in lipid remodelling.

### Zeta potential measurements revealed differential surface charge properties

Zeta potential measurements at pH 7.4 revealed notable differences in the surface potential of the tested strains. The WT strain showed the most negative surface potential at −31.3 ± 0.6 mV, which was considered as the reference potential. Δ*relZ* mutant showed a reduction in surface charge to −26.5 ± 0.6 mV, depicting an 18.2% decrease in absolute zeta potential relative to WT. The Δ*relZ*+pRelZ showed zeta potential values of −29.8 ± [0.4] mV, almost restoring the WT phenotype **(Figure 8)**. The difference in surface potential (5.8 mV) indicated a significant compromise in the electrostatic properties of the Δ*relZ* cell surface, which might be potentially associated with enhanced permeability. The measurement was carried out at a constant pH of 7.4 across all strains, ensuring that observed differences reflected intrinsic surface properties rather than pH-dependent variations in the ionization states. This change in potential between strains could also be correlated with changes in membrane lipid composition in *ΔrelZ* compared with WT, as elaborated in previous sections [reduced anionic lipids/cardiolipin/specific phospholipids].

**Fig 8.**
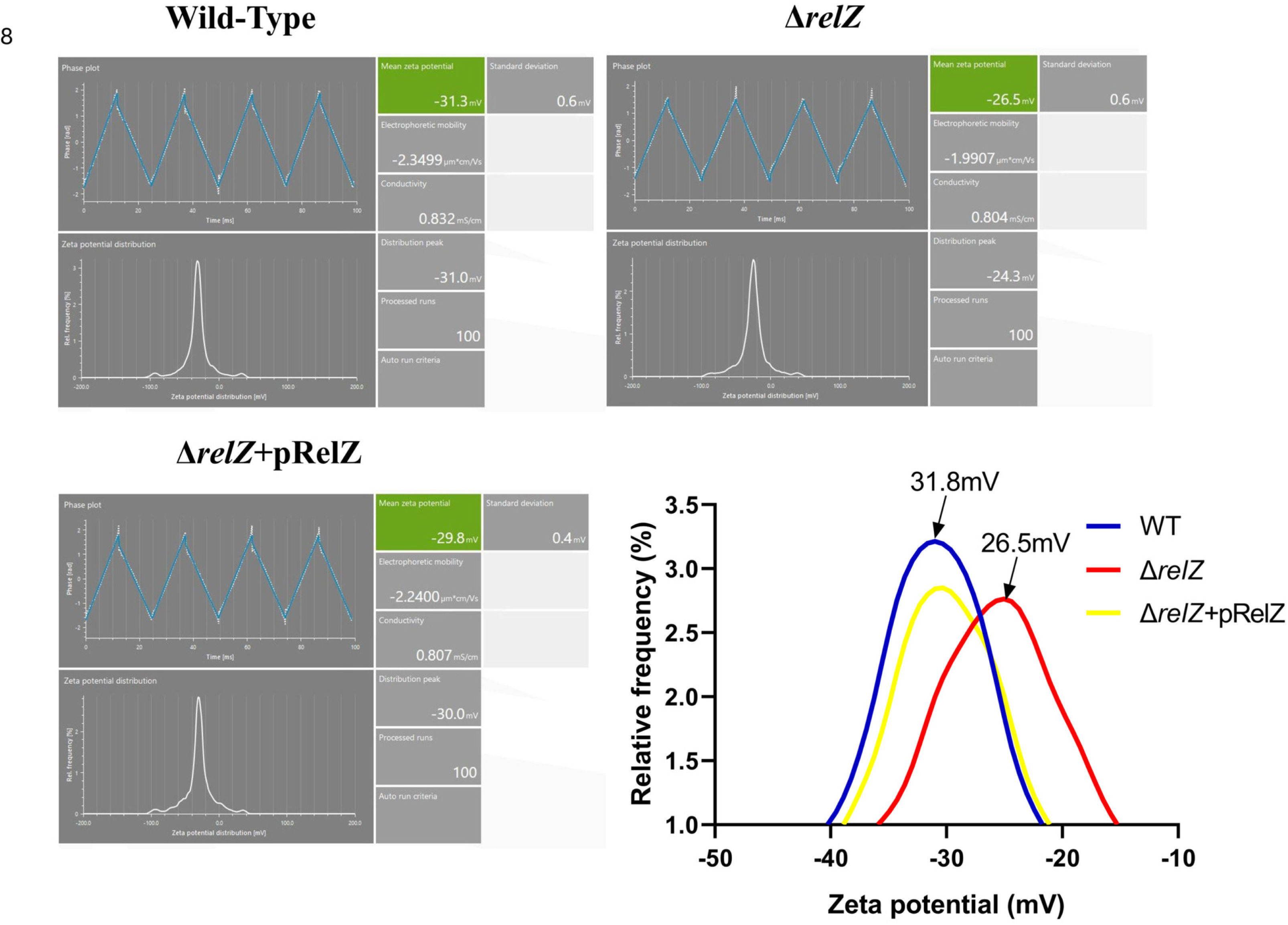
Zeta potential values of WT, Δ*relZ*, and Δ*relZ*+pRelZ strain at pH 7.4

## DISCUSSION

The stringent response is a highly conserved physiological response mounted by bacteria under stress. The Rel enzyme (bifunctional (p)ppGpp synthetase/hydrolase) has been known to be the key regulator of the stringent response in *M. smegmatis,* and small alarmone synthetase-RelZ has added another dimension to it (18, 34). Evidently, Δ*rel* mutant strain has been shown to be tolerant to many antibiotics (23). Notably, unlike Δ*rel* strain (23), deletion of RelZ increased its sensitivity towards a broad spectrum of antibiotics. The role of SAS in antibiotic tolerance has been shown to vary between species. In *S. aureus*, cell wall stress has been shown to induce the RelP and RelQ expression thereby promoting tolerance to antibiotics targeting cell wall synthesis (15). In *E. faecalis*, the degree of vancomycin tolerance has been shown to follow a pattern in selected strains like Δ*relA*Δ*relQ_Ef_* strain (Double knockout; less tolerant) < Δ*relQ_E_*_f_ strain < wild type < *ΔrelA* strain (most tolerant) (43). In scanning electron microscopy, unlike Δ*rel* strain (30), we observed that the cell length of the Δ*relZ* strain was identical to that of the WT under normal conditions. Surprisingly, under antibiotic stress, the *ΔrelZ* strain was also observed to show no change in cell length, but the WT and Δ*relZ*+pRelZ cells were elongated. The cell size and shape have been coupled with metabolism and transport to limit intracellular drug burden and support survival. Evidently, antibiotics have been shown to induce bacterial cell elongation under stress, thereby reducing drug influx by lowering the surface-to-volume (S/V) ratio and diluting intracellular cytosolic drug concentrations, and enhancing tolerance (44). This morphological distinction provides key mechanistic insight into antibiotic tolerance, elongated bacteria demonstrate enhanced capacity to withstand antibiotic stress, whereas non-elongated cells, like those in the *ΔrelZ* strain, display more susceptibility. These observations aligned seamlessly with our tolerant assay data, where the *ΔrelZ* strain’s lack of elongation correlated directly with its increased sensitivity to the antibiotic.

Bacteria typically live in dense and diverse communities. The mycobacterial stringent response is vital for biofilm formation. Under SEM, we observed that Δ*relZ* biofilms exhibited abundant voids and a sparse architecture, in contrast, the wild-type showed a dense, interwoven fibrillar matrix with embedded rod-shaped cells. Our AFM data quantitatively validated this disparity, which demonstrated compromised thickness and reduced RMS roughness in Δ*relZ* compared to wild-type. The Δ*relZ* strain exhibited markedly reduced thickness and roughness, providing direct insight into the essential role of RelZ in fostering a robust, protective biofilm matrix (45). Glycopeptidolipid gene which are involved in biofilm formation were downregulated in Δ*relZ* strains. Earlier, (p)ppGpp has been reported to affect biofilm formation in several bacterial species. (p)ppGpp mutant strain in pseudomonas strain leads to looser, less cohesive structures (46). In *Enterococcus faecalis*, (p)ppGpp-deficient mutants formed thinner, less cohesive biofilms with reduced biovolume and increased detachment (45, 47, 48).

The persister population in the Δ*relZ* strains was also compromised when subjected to a high dose of the first-line TB drug. The synthetic diterpene DMNP (4-(4,7-DiMethyl-1,2,3,4-tetrahydroNaphthalene-1-yl)Pentanoic acid) has been shown to specifically inhibit (pp)pGpp synthetases Rel_Msm_ and RelZ thereby limiting the persistence (48). The formation of persister cells has been shown to involve slow growth phenotype and downregulation of the metabolism (49). As elucidated by our lipidomics data, Δ*relZ* had lesser storage lipids, crucial carbon resource, for buffering energy for dormancy and persistence (50). The lipidomics data also provided insight into the differential regulation of many structural lipids, such as PG, PE, and Cardiolipin, that were downregulated in the Δ*relZ* strain (51, 52), which could potentially increase the permeability across the cell, as confirmed by EtBr flux assay and changes in zeta potential.

Furthermore, gene expression analysis of WT, Δ*relZ*, and the Δ*relZ*+pRelZ revealed differential gene regulation. The pyruvate dehydrogenase complex (MSMEG_4712) was downregulated in the Δ*relZ* strain potentially leading to the shortage of acetyl-CoA and ATP. Here, acetyl-CoA is also a precursor for lipid biosynthesis and lack of it might have increased dependence on alternative lipid sources to meet energy demands under stress (53). This is supported by the upregulation of the *cydA* in the Δ*relZ* strain, which could be a compensatory mechanism in response to energy limitation. FasII genes such as *fabD* (MSMEG_4325), FA desaturase (MSMEG_1886), and *kasA* (MSMEG_4325) were also observed to be upregulated, indicating a compensatory mechanism as acetyl-CoA became limiting. Upregulation of porins (MSMEG_0965) indicated more drug entry in the Δ*relZ* strain, which aligned with our antibiotic susceptibility assay. The downregulation of the glycosyltransferase and glycopeptidolipid genes aligned with our biofilm data. Glycosyl transferase (MSMEG_0392) utilizes sugar as a substrate (41), and its downregulation in the Δ*relZ* strain is also suggestive of compromised metabolism and glycopeptidolipid synthesis. Glycopeptidolipids (MSMEG_0412) are responsible for biofilm formation (43) and were evident in our biofilm data. Their downregulation is a direct cause of the observed depletion of PG, PI, Cardiolipin, and PIMs, representing an adaptive trade-off in which the energy-starved KO cell suppresses ATP-expensive complex phospholipid synthesis. The downregulation of tetR1/2 (MSMEG_ 5424, MSMEG_4022), *gyrA* (MSMEG_0006), the rifampicin *arr* gene (MSMEG_1221), and the monooxygenase coupling protein (MSMEG_1974) revealed a profound collapse of adaptive stress responses in the *ΔrelZ* strain. Similarly, in *Lactococcus lactis* F44, TetR1/2 repressors have been shown to control inducible stress regulons that are critical for antibiotic tolerance (54). The rifampicin *arr* gene downregulation in *ΔrelZ* strain could have limited drug-specific efflux (55), made the bacteria more sensitive to drugs. *gyrA* suppression might impair topological remodelling (56) which is also necessary for stress gene activation. The marginal downregulation of a monooxygenase-coupling protein (MSMEG_1974) in the *ΔrelZ* strain could also result in inefficient electron transfer during oxidative metabolism and increased intracellular reactive oxygen species (57). Transcriptome-wide RNA-seq analysis to comprehensively identify RelZ-regulated genes and pathways will be carried out in future studies,

Our lipidomic profiling aligned with the observed phenotypic alterations and RT-PCR gene expression data. Specifically, the diminished abundance of key cell wall lipids, such as PG, PI, cardiolipins, PIMs, etc., in the Δ*relZ* strain corroborated compromised membrane integrity and disrupted biofilm characteristics. Although the mutant strain has become more permeable, surprisingly, the level of mycolic acid was higher. This could be attributed to the low levels of TMM, an important contributor to TDM formation that also prevents the transfer of mycolic acid to the arabinogalactan, as observed in the Mmpl3 mutant of *Mycobacterium tuberculosis* (42). Our results suggest the pivotal role of *relZ* in modulating lipid homeostasis, which could confer antibiotic persistence and stress adaptation in *Mycobacterium smegmatis*.

As established, RelZ synthesizes pGpp and harbors an RNase HII domain for R-loop resolution, independent of the canonical (p)ppGpp synthetase/hydrolase activity, which remains unaltered in *ΔrelZ*. Thus, the observed phenotypes, such as the antibiotic sensitivity, persistence, altered lipid metabolism, disrupted biofilms, and membrane changes, may be due to pGpp deficiency, RNase HII loss, or their interplay, rather than from global (p)ppGpp depletion, which would be studied in near future. Together, our results revealed crucial role of RelZ in orchestrating bacterial persistence, antibiotic tolerance, and adaptation, positioning this small alarmone synthetase as a potential target in mycobacteria.

## Acknowledgement

KS acknowledges DBT, Government of India, for the RLS fellowship and Research funding. KS acknowledges BITS-Pilani Hyderabad for CDRF II, additional CRG, and RIG grants. KS acknowledges Anusandhan National Research Foundation (ANRF), Department of Science and Technology, Govt. of India, for research funding. SKS acknowledges BITS Pilani Hyderabad campus and the Department of Biotechnology, Government of India, for the fellowship. Raghav Worah acknowledges BITS Pilani Hyderabad campus for the fellowship. We acknowledge Komal Naresh Bangar for sorting the lipid data using Python.

## References

1. Sinha SK, Rs N, Devarakonda Y, Rathi A, Reddy Regatti P, Batra S, Syal K. 2023. Tale of Twin Bifunctional Second Messenger (p)ppGpp Synthetases and Their Function in Mycobacteria. ACS Omega 8:32258–32270.

2. Cashel M, Gallant J. 1969. Two compounds implicated in the function of the RC gene of Escherichia coli. Nature 221:838–41.

3. Syal K, Maiti K, Naresh K, Chatterji D, Jayaraman N. 2015. Synthetic glycolipids and (p)ppGpp analogs: development of inhibitors for mycobacterial growth, biofilm and stringent response. Adv Exp Med Biol 842:309–27.

4. Syal K, Bhardwaj N, Chatterji D. 2017. Vitamin C targets (p)ppGpp synthesis leading to stalling of long-term survival and biofilm formation in Mycobacterium smegmatis. FEMS Microbiol Lett 364.

5. Primm TP, Andersen SJ, Mizrahi V, Avarbock D, Rubin H, Barry CE, 3rd. 2000. The stringent response of Mycobacterium tuberculosis is required for long-term survival. J Bacteriol 182:4889-98.

6. Ojha AK, Mukherjee TK, Chatterji D. 2000. High intracellular level of guanosine tetraphosphate in Mycobacterium smegmatis changes the morphology of the bacterium. Infect Immun 68:4084–91.

7. Syal K, Joshi H, Chatterji D, Jain V. 2015. Novel pppGpp binding site at the C-terminal region of the Rel enzyme from Mycobacterium smegmatis. FEBS J 282:3773–85.

8. Syal K, Flentie K, Bhardwaj N, Maiti K, Jayaraman N, Stallings CL, Chatterji D. 2017. Synthetic (p)ppGpp Analogue Is an Inhibitor of Stringent Response in Mycobacteria. Antimicrob Agents Chemother 61.

9. Bhardwaj N, Syal K, Chatterji D. 2018. The role of omega-subunit of Escherichia coli RNA polymerase in stress response. Genes Cells 23:357–369.

10. Gaca AO, Kudrin P, Colomer-Winter C, Beljantseva J, Liu K, Anderson B, Wang JD, Rejman D, Potrykus K, Cashel M, Hauryliuk V, Lemos JA. 2015. From (p)ppGpp to (pp)pGpp: Characterization of Regulatory Effects of pGpp Synthesized by the Small Alarmone Synthetase of Enterococcus faecalis. J Bacteriol 197:2908–19.

11. Syal K, Chatterji D. 2018. Vitamin C: A Natural Inhibitor of Cell Wall Functions and Stress Response in Mycobacteria. Adv Exp Med Biol 1112:321–332.

12. Maiti K, Syal K, Chatterji D, Jayaraman N. 2017. Synthetic Arabinomannan Heptasaccharide Glycolipids Inhibit Biofilm Growth and Augment Isoniazid Effects in Mycobacterium smegmatis. Chembiochem 18:1959–1970.

13. Krishnan S, Chatterji D. 2020. Pleiotropic Effects of Bacterial Small Alarmone Synthetases: Underscoring the Dual-Domain Small Alarmone Synthetases in Mycobacterium smegmatis. Front Microbiol 11:594024.

14. Gaca AO, Colomer-Winter C, Lemos JA. 2015. Many means to a common end: the intricacies of (p)ppGpp metabolism and its control of bacterial homeostasis. J Bacteriol 197:1146–56.

15. Geiger T, Kästle B, Gratani FL, Goerke C, Wolz C. 2014. Two small (p)ppGpp synthases in Staphylococcus aureus mediate tolerance against cell envelope stress conditions. J Bacteriol 196:894–902.

16. Kim JN, Ahn SJ, Seaton K, Garrett S, Burne RA. 2012. Transcriptional organization and physiological contributions of the relQ operon of Streptococcus mutans. J Bacteriol 194:1968–78.

17. Murdeshwar MS, Chatterji D. 2012. MS_RHII-RSD, a dual-function RNase HII-(p)ppGpp synthetase from Mycobacterium smegmatis. J Bacteriol 194:4003–14.

18. Petchiappan A, Naik SY, Chatterji D. 2020. RelZ-Mediated Stress Response in Mycobacterium smegmatis: pGpp Synthesis and Its Regulation. J Bacteriol 202.

19. Nishino T, Gallant J, Shalit P, Palmer L, Wehr T. 1979. Regulatory nucleotides involved in the Rel function of Bacillus subtilis. J Bacteriol 140:671–9.

20. Yang J, Anderson BW, Turdiev A, Turdiev H, Stevenson DM, Amador-Noguez D, Lee VT, Wang JD. 2020. The nucleotide pGpp acts as a third alarmone in Bacillus, with functions distinct from those of (p) ppGpp. Nat Commun 11:5388.

21. Syal K, Rs N, Reddy M. 2021. The extended (p)ppGpp family: New dimensions in Stress response. Curr Res Microb Sci 2:100052.

22. Rs N, Sinha SK, Batra S, Regatti PR, Syal K. 2024. Promoter characterization of relZ-bifunctional (pp)pGpp synthetase in mycobacteria. Genes Cells 29:710–721.

23. Gupta KR, Kasetty S, Chatterji D. 2015. Novel functions of (p)ppGpp and Cyclic di-GMP in mycobacterial physiology revealed by phenotype microarray analysis of wild-type and isogenic strains of Mycobacterium smegmatis. Appl Environ Microbiol 81:2571–8.

24. Kadeřábková N, Mahmood AJS, Mavridou DAI. 2024. Antibiotic susceptibility testing using minimum inhibitory concentration (MIC) assays. NPJ Antimicrob Resist 2:37.

25. Jakkala K, Ajitkumar P. 2019. Hypoxic Non-replicating Persistent Mycobacterium tuberculosis Develops Thickened Outer Layer That Helps in Restricting Rifampicin Entry. Front Microbiol 10:2339.

26. Harms A, Fino C, Sørensen MA, Semsey S, Gerdes K. 2017. Prophages and Growth Dynamics Confound Experimental Results with Antibiotic-Tolerant Persister Cells. mBio 8.

27. Raab N, Bachelet I. 2017. Resolving biofilm topography by native scanning electron microscopy. J Biol Methods 4:e70.

28. Jonas K, Tomenius H, Kader A, Normark S, Römling U, Belova LM, Melefors O. 2007. Roles of curli, cellulose and BapA in Salmonella biofilm morphology studied by atomic force microscopy. BMC Microbiol 7:70.

29. Naresh K, Avaji PG, Maiti K, Bharati BK, Syal K, Chatterji D, Jayaraman N. 2012. Synthesis of beta-arabinofuranoside glycolipids, studies of their binding to surfactant protein-A and effect on sliding motilities of M. smegmatis. Glycoconj J 29:107–18.

30. Gupta KR, Baloni P, Indi SS, Chatterji D. 2016. Regulation of Growth, Cell Shape, Cell Division, and Gene Expression by Second Messengers (p)ppGpp and Cyclic Di-GMP in Mycobacterium smegmatis. J Bacteriol 198:1414–22.

31. Raghunandanan S, Jose L, Gopinath V, Kumar RA. 2019. Comparative label-free lipidomic analysis of Mycobacterium tuberculosis during dormancy and reactivation. Sci Rep 9:3660.

32. Li XZ, Zhang L, Nikaido H. 2004. Efflux pump-mediated intrinsic drug resistance in Mycobacterium smegmatis. Antimicrob Agents Chemother 48:2415–23.

33. Dutta NK, Klinkenberg LG, Vazquez MJ, Segura-Carro D, Colmenarejo G, Ramon F, Rodriguez-Miquel B, Mata-Cantero L, Porras-De Francisco E, Chuang YM, Rubin H, Lee JJ, Eoh H, Bader JS, Perez-Herran E, Mendoza-Losana A, Karakousis PC. 2019. Inhibiting the stringent response blocks Mycobacterium tuberculosis entry into quiescence and reduces persistence. Sci Adv 5:eaav2104.

34. Krishnan S, Petchiappan A, Singh A, Bhatt A, Chatterji D. 2016. R-loop induced stress response by second (p)ppGpp synthetase in Mycobacterium smegmatis: functional and domain interdependence. Mol Microbiol 102:168–82.

35. Ojkic N, Serbanescu D, Banerjee S. 2022. Antibiotic Resistance via Bacterial Cell Shape-Shifting. mBio 13:e0065922.

36. Muhamad Hendri NA, Nor Amdan NA, Dounis SO, Sulaiman Najib N, Louis SR. 2024. Ultrastructural and morphological studies on variables affecting Escherichia coli with selected commercial antibiotics. Cell Surf 11:100120.

37. Traxler MF, Summers SM, Nguyen HT, Zacharia VM, Hightower GA, Smith JT, Conway T. 2008. The global, ppGpp-mediated stringent response to amino acid starvation in Escherichia coli. Mol Microbiol 68:1128–48.

38. Vijay S, Vinh DN, Hai HT, Ha VTN, Dung VTM, Dinh TD, Nhung HN, Tram TTB, Aldridge BB, Hanh NT, Thu DDA, Phu NH, Thwaites GE, Thuong NTT. 2017. Influence of Stress and Antibiotic Resistance on Cell-Length Distribution in Mycobacterium tuberculosis Clinical Isolates. Front Microbiol 8:2296.

39. Patil V, Jain V. 2021. Understanding Metabolic Remodeling in Mycobacterium smegmatis to Overcome Energy Exigency and Reductive Stress Under Energy-Compromised State. Front Microbiol 12:722229.

40. Abrahams KA, Besra GS. 2018. Mycobacterial cell wall biosynthesis: a multifaceted antibiotic target. Parasitology 145:116–133.

41. Parish T, Liu J, Nikaido H, Stoker NG. 1997. A Mycobacterium smegmatis mutant with a defective inositol monophosphate phosphatase gene homolog has altered cell envelope permeability. J Bacteriol 179:7827–33.

42. Grzegorzewicz AE, Pham H, Gundi VA, Scherman MS, North EJ, Hess T, Jones V, Gruppo V, Born SE, Korduláková J, Chavadi SS, Morisseau C, Lenaerts AJ, Lee RE, McNeil MR, Jackson M. 2012. Inhibition of mycolic acid transport across the Mycobacterium tuberculosis plasma membrane. Nat Chem Biol 8:334–41.

43. Abranches J, Martinez AR, Kajfasz JK, Chávez V, Garsin DA, Lemos JA. 2009. The molecular alarmone (p)ppGpp mediates stress responses, vancomycin tolerance, and virulence in Enterococcus faecalis. J Bacteriol 191:2248–56.

44. Cylke C, Si F, Banerjee S. 2022. Effects of antibiotics on bacterial cell morphology and their physiological origins. Biochem Soc Trans 50:1269–1279.

45. Salzer A, Keinhörster D, Kästle C, Kästle B, Wolz C. 2020. Small Alarmone Synthetases RelP and RelQ of Staphylococcus aureus Are Involved in Biofilm Formation and Maintenance Under Cell Wall Stress Conditions. Frontiers in Microbiology Volume 11–2020.

46. Liu H, Xiao Y, Nie H, Huang Q, Chen W. 2017. Influence of (p)ppGpp on biofilm regulation in Pseudomonas putida KT2440. Microbiol Res 204:1–8.

47. Chávez de Paz LE, Lemos JA, Wickström C, Sedgley CM. 2012. Role of (p)ppGpp in biofilm formation by Enterococcus faecalis. Appl Environ Microbiol 78:1627–30.

48. Tkachenko AG, Kashevarova NM, Sidorov RY, Nesterova LY, Akhova AV, Tsyganov IV, Vaganov VY, Shipilovskikh SA, Rubtsov AE, Malkov AV. 2021. A synthetic diterpene analogue inhibits mycobacterial persistence and biofilm formation by targeting (p)ppGpp synthetases. Cell Chem Biol 28:1420–1432.e9.

49. Salzer A, Wolz C. 2023. Role of (p)ppGpp in antibiotic resistance, tolerance, persistence and survival in Firmicutes. Microlife 4:uqad009.

50. Shi L, Sohaskey CD, Pheiffer C, Datta P, Parks M, McFadden J, North RJ, Gennaro ML. 2010. Carbon flux rerouting during Mycobacterium tuberculosis growth arrest. Mol Microbiol 78:1199–215.

51. Yang Z, Goodall ECA, Zhang B, Torres VVL, Rooke JL, Pullela K, Costa RMD, Icke C, Blaskovich MAT, Legood S, Cunningham AF, Vollmer W, Bryant JA, Henderson IR. 2025. Loss of cardiolipin and porins bypasses the essentiality of the sigma E cell envelope stress response in Escherichia coli. mBio 16:e01613–25.

52. Rowlett VW, Mallampalli VKPS, Karlstaedt A, Dowhan W, Taegtmeyer H, Margolin W, Vitrac H. 2017. Impact of Membrane Phospholipid Alterations in Escherichia coli on Cellular Function and Bacterial Stress Adaptation. Journal of Bacteriology 199:10.1128/jb.00849-16.

53. Venugopal A, Bryk R, Shi S, Rhee K, Rath P, Schnappinger D, Ehrt S, Nathan C. 2011. Virulence of Mycobacterium tuberculosis depends on lipoamide dehydrogenase, a member of three multienzyme complexes. Cell Host Microbe 9:21–31.

54. Jian P, Liu J, Li L, Song Q, Zhang D, Zhang S, Chai C, Zhao H, Zhao G, Zhu H, Qiao J. 2024. AcrR1, a novel TetR/AcrR family repressor, mediates acid and antibiotic resistance and nisin biosynthesis in Lactococcus lactis F44. J Dairy Sci 107:6576–6591.

55. Swaminath S, Pradhan A, Nair RR, Ajitkumar P. 2022. Deletion of rifampicin-inactivating mono-ADP-ribosyl transferase gene of Mycobacterium smegmatis globally altered gene expression profile that favoured increase in ROS levels and thereby antibiotic resister generation. Current Research in Microbial Sciences 3:100142.

56. Guha S, Udupa S, Ahmed W, Nagaraja V. 2018. Rewired Downregulation of DNA Gyrase Impacts Cell Division, Expression of Topology Modulators, and Transcription in Mycobacterium smegmatis. J Mol Biol 430:4986–5001.

57. Ortega Ugalde S, de Koning CP, Wallraven K, Bruyneel B, Vermeulen NPE, Grossmann TN, Bitter W, Commandeur JNM, Vos JC. 2018. Linking cytochrome P450 enzymes from Mycobacterium tuberculosis to their cognate ferredoxin partners. Applied Microbiology and Biotechnology 102:9231–9242.

